# miRNA-Mediated Expression Control Calibrates Developmental Regulator Based Regeneration

**DOI:** 10.64898/2026.12.17.774963

**Authors:** Ryan A. Nasti, Min Shao, James G. Thomson

## Abstract

Plant transformation remains heavily bottlenecked by tissue regeneration inefficiencies. While the use of developmental regulatory gene cassettes has been shown to improve regeneration, when constitutively expressed they can cause developmental defects. Existing remedies such as the use of inducible or tissue-specific promoters, or recombinase-mediated excision are effective but must be optimized in every new species. To resolve this problem, cassettes with encoded miRNA396 target sequences leverage the native transcript regulation machinery for expression control. This system for controlled developmental gene expression successfully suppressed phenotypic defects while boosting regenerated shoot production in both *Nicotiana benthamiana* and citrus. By only requiring short recognition sequence changes, these encoded miRNA targets thus present a more adaptable method to control expression of developmental regulatory genes.

## Main text

Plant biotechnology has long relied on the regeneration of explant tissues transfected with genome engineering reagents to establish new modified varieties.^1^ This process has proved challenging due to the time, technical precision and species-specific adjustments required to successfully regenerate those tissues into plants. Lately, advancements have been made with the use of developmental regulatory gene (DR) overexpression cassettes to boost the speed and efficiency of regeneration across a variety of plant species.^2^ Overexpression of somatic embryo patterning genes including *BABY BOOM* (*BBM*) and *WUSCHEL* (*WUS*) have successfully been used in monocot species^3^, whereas meristem patterning genes such as *ISOPENTENYL TRANSFERASE* (*IPT*), *SHOOTMERISTEMLESS* (*STM*), and *PLETHORA5* (*PLT5*) have been applied in dicot species.^4-5^ In addition to these growth inducing factors, protein fusions of *GROWTH-REGULATING FACTOR* (*GRF*) and its cofactor *GRF-INTERACTING FACTOR* (*GIF*) have been employed as growth progression cassettes.^6^ DR cassettes have thus enabled genetic transformation in species recalcitrant to classical regeneration techniques as well as improving the speed and efficiency for more amenable species.

While great strides have been made with applications of DR technologies, their use is far from optimized. One particularly troublesome aspect seen with the DR cassettes are the “runaway” effects of continued high expression.^5,7-8^ Since the majority of tested DRs are core developmental transcription factors, when these genes are constitutively expressed, developmental dysregulation can manifest during regeneration or in the derived plants. Different strategies have been employed to modulate the expression of the DR cassette including the use of inducible or tissue specific promoters, recombinase excision, or combinations of these approaches.^8-9^ Despite their effective use, such systems require multiple components to be adjusted and function properly in each new species. This level of synthetic engineering can serve as a considerable barrier to entry and limits the rate at which these technologies can be widely adopted. Looking to find a simpler method of DR regulation, we sought to develop a way to directly control the DR transcript itself instead of the complex manipulation of expression elements, like promoters or terminators.

Natively in plant development, microRNAs (miRNAs) serve this purpose by targeting the RNA degradation machinery to transcripts based on sequence specific recognition motifs.^10^ Using miRNA sequences, *ARGONAUTE* proteins are directed to the complimentary RNA sequences to cleave and degrade those transcripts, effectively silencing gene expression.^11^ One established miRNA regulatory relationship is found between miR396 and members of the *GRF* gene family.^12^ Within the transcript of *GRF* genes there is a miR396 binding site that will lead to the downregulation of the *GRF* mRNA wherever miR396 is expressed (Fig. 1A). Previous research shows that short tandem target mimics (STTMs) act as effective sponges for native miRNAs.^13^ Encoding these STTM transcripts with modified binding sites allows them to sequester their corresponding miRNAs without triggering the break down mechanism. Such STTM cassettes have been used to target various miRNAs^13^, including those that downregulate regeneration factors like the miR4407–*IPT3*^14^ or the miR396–*GRF*^15^ modules.

**Figure 1.**
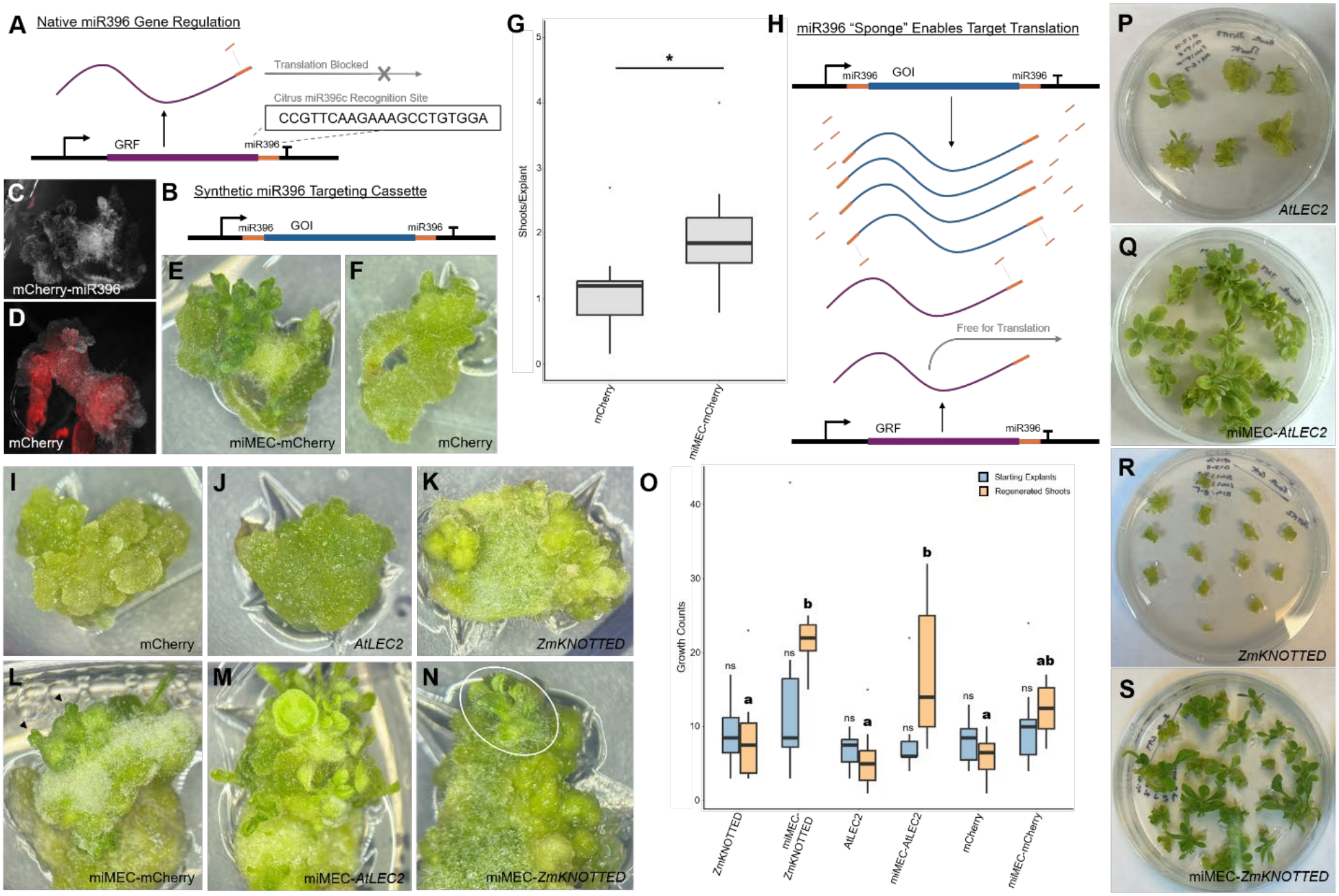
miMEC Transcripts Improve Regeneration Rates in *N. benthamiana*. miRNAs recognize specific sequence motifs in their target transcript. One example of this is with miR396 which targets members of the *GRF* gene family for degradation (A). Adding miR396 target sequences onto the transcript of a gene of interest (B), like mCherry, leads to downregulation (C) compared to the transcript without the miRNA target (D). Interestingly, regeneration rate improved with the miR396 target-mCherry compared to unmodified mCherry (E-G). This boost in regeneration rate is from the native miRNAs binding the more abundant synthetic miMEC transcript, allowing the GRF to be expressed (H). miR396 target sequences were thus added onto *AtLEC2* and *ZmKNOTTED* cassettes to control their expression and limit developmental phenotypes. The unregulated transcripts showed lowered shoot progression and more dysregulation (I-K) compared to miMEC versions (L-N, O: shooting counts). From regenerative sites, individual shoots were propagated to track their growth. The transferred shoots from the *AtLEC2* (P) and *ZmKNOTTED* (R) treatments were yellowed and dysregulated whereas a greater number of normally developing shoots were regenerated with miMEC-*AtLEC2* (Q) and miMEC- *ZmKNOTTED* (S).

Looking to take advantage of such transcript regulation, we encoded miR396 target sequences in the 5’ and 3’ UTRs of a mCherry cassette (Fig. 1B). Unlike the STTM or other miRNA target mimics, we chose a design that uses the exact complimentary sequence to the endogenous miRNA. In contrast with the stable STTM design, by using the exact complimentary sequence the target transcript will instead be broken down when miR396 is natively expressed in the host tissues. Subsequently, in explants treated with this miR396 targeted mCherry cassette the fluorescence signal is downregulated (Fig. 1C) compared to the standard mCherry transcript (Fig. 1D). Interestingly, in the treatments with the miRNA target sequence, an increased rate of shooting was also observed compared to the unmodified mCherry cassette (Fig. 1E-G). Consequently, the mCherry transcripts with miRNA target sites sequester native miR396, extending the *GRF* expression within the regenerating tissues to promote growth (Fig. 1H).

This demonstration consequently presents two viable miRNA regulation methods. For many encoded transcripts, the contents are more effective if they are maintained in the long-term. In those cases, using the direct target sequence would not be the optimal design and an STTM cassette would be more useful. However, given the negative developmental phenotypes observed with the constitutively expressed DRs, using the direct miRNA targets instead provides a strategy to reduce those developmental penalties. Encoding these miRNA-meditated expression control (miMEC) elements on a given DR transcript would therefore provide synergistic benefits: mitigating the runaway effects of the DRs and promoting growth via the temporarily unregulated *GRF* genes.

Using such miMEC-DR cassettes carrying the candidate genes, *ZmKNOTTED* and *AtLEAFY COTYLEDON 2 (AtLEC2)*, we observed regeneration boosts compared to standard overexpression cassettes (Fig. 1O). Specifically, when the DR transcript lacked the miRNA recognition elements, the tissues remained undifferentiated longer and manifested with more distorted phenotypes (Fig. 1I-K; Supplemental Fig. 1). Meanwhile, with the miMEC-DR versions, normally differentiated shoots were produced at a higher rate (Fig. 1L-N; Supplemental Fig. 1). More strikingly, as the shoots were grown into plantlets, overexpression derived regenerants were yellower and dysregulated (Fig. 1P, R; Supplemental Fig. 3-4) compared to the greener, normally patterned miMEC-DR regenerants (Fig. 1Q, S; Supplemental Fig. 3-4), despite the majority of transferred shoots encoding the transgene (Supplemental Fig. 5).

While demonstrating the technology in *N. benthamiana* is effective for initial testing, real agricultural applicability will be seen in crop species. For this we looked to apply the technique in citrus. Citrus species are generally more challenging to regenerate in a scalable fashion, so boosts from DRs would be beneficial.^16-17^ Further, citrus is a high value crop facing severe biotic challenges from the *Candidatus Liberibacter asiaticus* pathogen that leads to citrus greening disease.^18^ High-throughput creation of genetic variation with technologies like DR-based regeneration holds strong potential to combat this disease. Therefore, with its limited regeneration capacity and pressing agronomic issues, citrus is an ideal target for miMEC-DR development.

To determine the impact of different DRs in citrus, we first screened DR cassettes in explants from juvenile Carrizo (*Citrus sinensis* cv. Carrizo) seedlings. Unlike the normal, albeit infrequent, transgenic shoots produced by classical regeneration (Fig. 2A–B), using DRs such as *ZmKNOTTED* and *AtLEC2* in the Carrizo explants triggered negative developmental defects as seen in other species (Fig. 2C-F, Supplemental Fig. 6). However, when miR396 expression-controlled versions were used, like miMEC-*ZmKNOTTED* (Fig. 2G-H), we were able to obtain normally developing transgenic shoots. Thus indicating that miMEC-DRs can mitigate DR-induced developmental defects in a model citrus variety.

**Figure 2.**
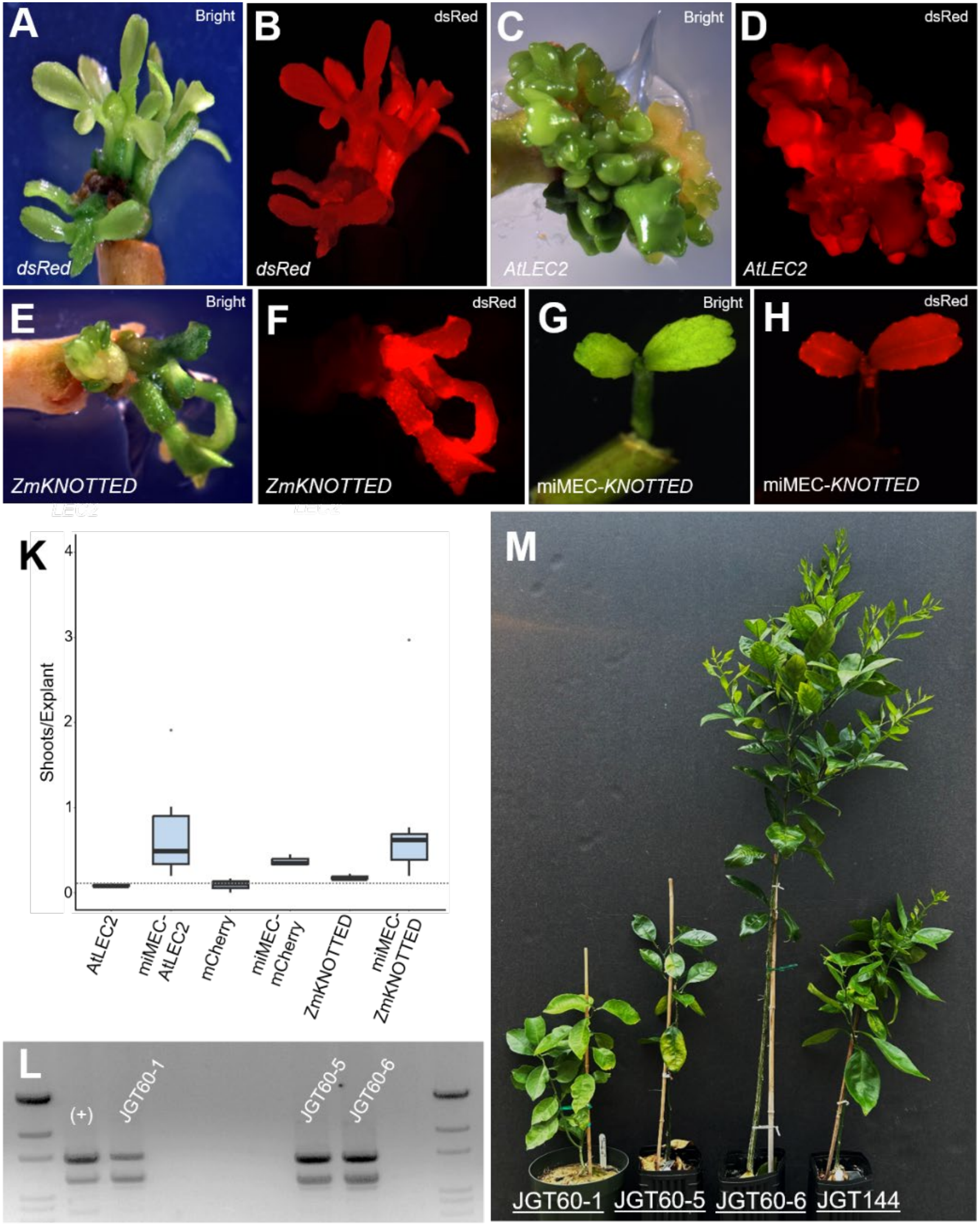
Application of miMEC-DRs in Citrus. At a low frequency, normal dsRed transgenics can be generated (A-B) with classical regeneration. When *AtLEC2* (C-D) or *ZmKNOTTED* (E-F) were applied to boost regeneration, the dsRed expressing transgenics manifested with severe developmental dysregulation. With the miMEC-DR version the developmental phenotypes were mitigated (G-H). In each treatment with the miMEC-DRs, shoots were produced at a higher frequency than their unmodified counterpart (K). From the miMEC-*AtLEC2* regenerants, shoots were PCR screened for the transgene (L; JGT60-# for different regenerants) before grafting and growing to maturity in the greenhouse. These plants showed no apparent developmental phenotypes (M) when compared to mCherry control plants (M, JGT144).

Seeking to leverage this expression control to overcome recalcitrance in more challenging cultivars, we next introduced the miMEC-DRs to explants from mature Washington Navel plants (*Citrus sinensis* cv. Washington Navel). The miMEC treated explants produced normally developing shoots at a higher frequency than those transformed with overexpression cassettes (Fig. 2K). These shoots derived from these mature tissues were micrografted in culture (Supplemental Fig. 7A-D) prior to greenhouse transfer. Despite retaining the integrated miMEC-DR transgene (Fig. 2L), the derived plants displayed no obvious growth or patterning defects (Fig. 2M). This indicates that the miR396 miMEC cassettes maintain expression control over the DR throughout the growth of the regenerated citrus plants.

Achieving sustained, tunable control over DR expression has paved the way for major strides in plant tissue regeneration technologies. As demonstrated here in both *N. benthamiana* and citrus, miMEC-DR cassettes offer a robust, cross-species platform for delivering this precise control. Particularly beneficial to the utility of the miMEC-DR cassettes is the adaptability of the design. Whereas other DR expression control platforms require troubleshooting of various reagent parameters (e.g. promoters, recombinases, etc.), the primary optimization point of the miMEC design is the miRNA target sequence. Given their short sequence lengths, oligos can be quickly and cheaply obtained for cloning efforts. Additionally, while evolution has led to developmental divergence, transcription factors (like the *GRF* family) and their miRNA targets have relatively high rates of conservation.^12, 19^ This was evident in the fact that the same miR396 recognition sequence was functional in both *N. benthamiana* and citrus. Therefore, this miMEC-DR design could be applied across clades, even if a single miRNA target site is unlikely to function universally. For this reason, identifying and encoding the proper recognition sequence for each species will be the key to this technology’s success.

These features demonstrate the potential of the miMEC-DRs to provide a fast and simple way to engineer control into the already promising DR-based regeneration methods. Whether targeting endogenous miRNAs with STTMs or using miMEC-DR cassettes, these approaches offer compact tools to control development and improve tissue regeneration. With further advancements possible using additional or alternate miRNA target sequences (including combinations of miRNA targets), tissue-specific miMEC cassettes or the delivery of isolated RNA transcripts encoding the miRNA targets, unique applications for miRNA regulation hold great promise for plant biotechnology. As these technologies advance, they increasingly enable the ability to perform more complex plant genetic engineering to better address the environmental stresses impacting crop growth.

## Methods

### Cloning and Plasmid Design

We used the GA*A*NTRY cloning system and a GA*A*NTRY-amenable EHA105 strain (JGT105) to generate T_i_ plasmids for testing miRNA target-based expression control.^20^ The initial GA*A*NTRY destination strain was developed by adding an nptII coding sequence driven by an Arabidopsis Ubiquitin 10 promoter/terminator cassette, termed JGT11. Next a Donor vector was produced that contained a CMV double 35S promoter -XhoI-XbaI-terminator cassette. Between the promoter/terminator cassette a tobacco omega enhancer 5’UTR -MluI-SpeI-LEC2 3’UTR was inserted creating pBDonor-KA4W11i2. In both the 5’ and 3’UTRs, a citrus miR396c target sequence (Gene ID: 104796671) was included. Initial mi396 sequence was identified from literature^21^ and used to screen against the *Citrus sinensis* GRF4 sequence. The miR396c sequence 5’ CCGTTCAAGAAAGCCTGTGGA was identified and used for pBDonor-KA4W11i2 vector development. Based on their previously observed roles in plant development and regenerating explant tissues, the coding sequences for *AtLEC2* (AT1G28300; Gene ID: 839724),^22^ and *ZmKnotted* (ZEAMMB73_Zm00001d03385; Gene ID: 542391)^23^ were synthesized (Azenta Life Sciences, South Plainfield, NJ) with MluI-SpeI ends. These chosen DRs were cloned into the MluI-SpeI sites of pBDonor-KA4W11i2 and assembled into the JGT11. Final strains include JGT60 (*AtLEC2* w/miR396); JGT153 (*AtLEC2* w/o miR396); JGT61 (*ZmKnotted* w/miR396); JGT152 (*ZmKnotted* w/o miR396); JGT140 (mCherry w/miR396); JGT144 (mCherry w/o miR396) which are referred to in name by their final assembly number (e.g. JGT60: *AtLEC2* w/miR396).

### *Nicotiana benthamiana* Regeneration

Seeds were sterilized and left to germinate in liquid ½ MS for 7-8 days before *Agrobacterium* treatment. *Agrobacterium* and seedlings prepared for co-culture were treated as in Cody et al (2023).^24^ After two days of co-culture with the treated *Agrobacterium*, explants were washed in sterile water and the explants were transferred to shoot induction media (4.4 g/L MS with vitamin, 30 g/L sucrose, adjusted to a pH of 5.8 with 1N NaOH; after autoclaving add 3 mg/L BAP, 300 mg/L cefotaxime). Both cotyledons and hypocotyls were used for initial tests, but differences were harder to determine in the hypocotyl treatments due to their higher latent regenerative potential (Supplemental Fig. 2). For this reason, we used N. benthamiana cotyledons for the remaining regeneration assays as regeneration boosts were more apparent (Supplemental Fig. 2).

After treatment, the regenerating explants were left to grow for 20 days before they were transferred to ½ MS media with no hormones. Transfer and growth on ½ MS allowed for the shoots to progress for easier counting. Shoot counts were taken from the regenerating explants at approximately 30 days post co-culture (10 days on ½ MS plates). Once shoot counts were taken, shoots were left for another week on ½ MS media to grow further before were separated and transferred to root inducing media (2.2 g/L MS with vitamin, 20 g/L sucrose, adjusted to a pH of 5.8 with 1N NaOH; after autoclaving add 300 mg/L cefotaxime). Approximately 7-10 days after transferring to root inducing media, photos were taken and DNA was collected for genotyping.

### Citrus Regeneration

For initial DR construct testing, stem explants with no nodes were collected from young Carrizo seedlings and used for transformation. These explants were regenerated using the same methods as in Thilmony *et al*. (2022).^25^

The *Agrobacterium*-mediated transformation of mature Washington Navel Orange was performed with a modified version of the protocol from Vladimir Orbovic *et al*. (2015).^17^ The tissue used for transformation was collected from mature Washington Navel Orange trees obtained from East Bay Nursery (Berkeley, California). For each strain, a 25 mL *Agrobacterium* culture was prepared in YEP medium with 100 mg/L kanamycin incubated at 28°C shaker at 225 rpm overnight. The *Agrobacterium* cultures were then centrifuged and the pellet resuspend in liquid inoculation medium (4.4 g/L MS salts with vitamins, 30 g/L sucrose, adjusted to a pH of 5.8 with 1N NaOH; after autoclaving add acetosyringone 40 mg/L, myo-inositol 100 mg/L, thiamine-HCL 1mg/L, pyridoxine1mg/L, nicotinic acid 1mg/L and BAP 1mg/L) to an OD_600_ of 0.3.

Specifically, from mature, fruit-bearing trees, branches of modest maturity (0.5-1 year-old) were selected, their leaves and thorns removed and cut into approximately 10 cm long segments. These stick segments were surface sterilized by soaking in 70% ethanol for 1 min, transferred to 20% bleach for 30 min, and rinsed three times with sterile water. The sterilized stick segments were further cut into 0.5-1cm internode explants. While cutting, the ends of the explant were cut at a 45-degree angle with each side’s cuts being in the opposite direction of the other. These explants were placed in a 50 mL polypropylene conical tube (Falcon) containing 0.4% Cellulase solution (Phytotech Labs) at room temperature for 20 min, before pouring off the Cellulase solution. After pouring off the Cellulase enzyme solution, the *Agrobacterium* re-suspension culture was immediately added to the conical tube with the explants. The top of this conical tube was then covered with Parafilm and 2–4 holes were made in the parafilm before it was placed under vacuum (200 mm Hg, Stratagene, Vacuum Control Station) for 10 min. The explants were transferred onto sterile filters to get rid of excess *Agrobacterium* suspension, before being moved to a plate (approximately 16 explants/plate) with co-culture media (R7100 4.05 g/L, 30 g/L sucrose, adjusted to a pH of 5.7 with 1N NaOH; after autoclaving add, acetosyringone 40 mg/L, myo-inositol 100 mg/L, thiamine-HCL 1mg/L, pyridoxine1mg/L, nicotinic acid 1mg/L, 2,4-D 1mg/L, NAA 1mg/L and BAP 1mg/L). After incubating plates for 2 days in dark at room temperature, explants were transferred to selection media (R7100 4.05 g/L, 30 g/L sucrose, adjusted to a pH of 5.7 with 1N NaOH; after autoclaving add, myo-inositol 100 mg/L, thiamine-HCL 1mg/L, pyridoxine1mg/L, nicotinic acid 1mg/L, BAP 6 mg/L, Kananmycin 70 mg/L, Timentin 400mg/L) and incubated in dark at 26°C for 3 weeks. After 3 three weeks, the explants were then transferred to lighted chamber (16 h light/8 h dark photoperiod) at 26°C. The explants were transferred to fresh selection media every 2 weeks until putative shoots formed. When approximately 10-12 mm, these putative shoots were harvested by excising the shoots (scion) from the explants and micrografting on sterile Carrizo rootstocks. Grafted plants were progressed in grafting medium (4.4g/L MS salts with vitamins, 70 g/L sucrose, adjusted to a pH of 5.8 with 1N NaOH. 8 g/L Agar Bacto) at 26 °C, 16 h light/8 h dark photoperiod. When scions developed new leaves and phenotypes indicating good health (deep green leaves and dense white roots, around one month after grafting), the plants were then planted into soil in a growth chamber at 26 °C, with 16 h light/8 h dark photo period. After growing for one month, the plants were moved to the greenhouse at 26°C, 16/8 light dark cycle.

### Growth Observation and Shoot Counting

In *N. benthamiana*, explants were let grow for 20 days before initial growth assessments were made. At this stage first observations were made (Supplemental Fig. 1B) but the growth sites on the explants were still largely undifferentiated (Supplemental Fig. 1C). Over the next 7-10 days, these growth sites would begin to transition to form shoots (Supplemental Fig. 1B). This progression occurred at different rates during this time period depending on the treatment, where the miMEC treatments grew larger and progressed to shoots more rapidly (Supplemental Fig. 1C-D) than the overexpression cassettes (Supplemental Fig. 1E-F). Individual shoots were counted to include both dysregulated (Fig. 1O; Supplemental Fig. 1G, labeled; H, blue circle) and normal looking shoots (Supplemental Fig. 1H, orange circle) to give an overall differentiation rate. Distorted leaflets or differentiated but not shoot-like structures (Supplemental Fig. 1G, labeled) were not counted. This led to an overestimation of the viable regenerants from the overexpression cassettes since the majority of regenerants from those were dysregulated (Supplemental Fig. 4). While some miMEC-DR growth sections appeared more dysregulated at earlier stages (Supplemental Fig. 1I) these would generally revert to normal phenotypes (Supplemental Fig. 1K) whereas the overexpression cassettes would generally remain with the distorted phenotypes (Supplemental Fig. 1J). A minor subset of the miMEC-DR regenerated shoots maintained dysregulated phenotypes (Supplemental Fig. 3G) indicating the potential for the expression control to fail.

Regenerating citrus cultures were maintained in the dark for 3 weeks at 26 °C after *Agrobacterium* co-culture. At this 3-week mark, some calli begin to appear on explants. Once the explants reached this stage, they were transferred into lighted chamber (cycling at 26 °C 16 h light/8 h dark photoperiod) for 2-3 weeks. This transfer induced the production of shoots from the cut ends of explants. Once shoots were forming, the number of normally developing shoots were counted (Fig. 2K, Supplemental Fig 7E-F). These putative shoots were allowed to develop until at least two leaves were seen and they measured approximately 10-12 mm (Fig 2G-H). After reaching this size the shoots were deemed suitable to progress and were excised from the explants and micrografted onto sterile Carrizo rootstocks. Grafted plants were progressed on grafting medium in a 26 °C, 16 h light/8 h dark photoperiod (Supplemental Fig 7 A-D). After 1-2 months, the plants were planted into soil in a growth chamber at 26 °C, with 16 h light/8 h dark photo period. After growing for another 1-2 months, the plants were moved to the greenhouse at 26 °C, 16/8 light dark cycle (Fig 2 M).

### Plant Tissue Imaging

Photographs of the plants and their tissues were recorded using a Nikon D7000 digital camera with an AF Micro Nikkor 60 mm 1:2.8 D lens or AF-S Nikkor 18–70 mm DX lens (Nikon Inc., Melville, NY) under tungsten lamps (Philips, 120 V, 300 W). The camera was set manually for all parameters including ISO sensitivity, focus, f-stop and time. A photography gray card was used as a reference to get the correct exposure. The callus images in petri plates were observed and photographed in a Leica MZ16-F (Leica Microsystems, Inc., Buffalo Grove, IL) stereo zoom light microscope equipped with a QImaging Retiga 2000 R fast cooled, digital color camera. To detect the red fluorescence from the mCherry expression cassette, a Leica MZ16FA dissecting microscope was used with a 590–650 nm bandpass filter. The excitation light provided was from 510 nm to 560 nm. Wild-type leaf tissues produce very little autofluorescence when examined under these conditions, whereas the transgenic tissues produce noticeable red fluorescence.

### Genotyping PCRs

From leaf tissues, 1 cm^2^ pieces were collected and genomic DNA was extracted using the Plant Tissue Protocols of Puregene DNA Purification Kit (Qiagen GmbH, Hilden, Germany). From the genomic DNA, primers specific to the 35S enhancer and 35S terminator (35S F62: 5’-GGATTGATGTGATATCTCCACTGACGTAAGG-3’; 35STerm R60: 5’-CCTTATCTGGGAACTACTCACACATTATTCTGGAG-3’) were used to amplify the transgene from both *N. benthamiana* and citrus samples. This amplicon will produce a double band due to amplifying from the multiple 35S enhancer sequences encoded within the cassette. To improve the PCR efficiency from genomic DNA, the DNA samples were predigested using a restriction enzyme without sequence targets in the amplicon, BamHI-HF (New England Biolabs Inc., USA), following the manufacturer’s instructed protocols. After digestion, 2.5uL of digested genomic DNA was used in a 25uL PCR reaction using the LongAmp Taq Polymerase (New England Biolabs Inc., USA). The reaction was run for 40 cycles with an annealing temperature of 58 °C and 1.5 min extension time.

## Author contributions

R.A.N performed the *N. benthamiana* regeneration experiments and wrote the manuscript, M.S. performed the citrus experiments, the molecular work in *N. benthamiana*, and edited the manuscript. J.G.T. built the constructs, designed experiments, and edited the manuscript.

## Competing interests

R.A.N is an inventor on a patent held by the University of Minnesota related to the application of developmental regulatory genes for biotechnological use.

## References

1. Youngstrom, C. et al. Unlocking regeneration potential: harnessing morphogenic regulators and small peptides for enhanced plant engineering. Plant J. 121 (2024).

2. Maren, N. A. et al. Genotype-independent plant transformation. Hortic. Res. 9 (2022).

3. Wang, N. et al. Leaf transformation for efficient random integration and targeted genome modification in maize and sorghum. Nat. Plants 9, 255–270 (2023).

4. Lian, Z. et al. Application of developmental regulators to improve in planta or in vitro transformation in plants. Plant Biotechnol. J. 20, 1622–1635 (2022).

5. Maher, M. F. et al. Plant regeneration from meristems and somatic tissue with expandable gene editing tools. Nat. Biotechnol. 38, 84–89 (2020).

6. Debernardi, J. M. et al. A GRF–GIF chimeric protein improves the regeneration efficiency of transgenic plants. Nat. Biotechnol. 38, 1274–1279 (2020).

7. Kelly, M. & Nasti, R. A. Regulating the regulators: how expression control improves regeneration with developmental genes. Mol. Plant 19, 444–446 (2026).

8. Lowe, K. et al. Morphogenic regulators Baby boom and Wuschel improve monocot transformation. Plant Cell 28, 1998–2015 (2016).

9. Lowe, K. et al. Rapid genotype “independent” Zea mays L. (maize) transformation via direct somatic embryogenesis. In Vitro Cell. Dev. Biol. Plant 54, 240–252 (2018).

10. Dong Q. et al. microRNAs and Their Roles in Plant Development. Front. Plant Sci. 13, 824240 (2022)

11. Yu, Y. et al. Plant microRNA maturation and function. Nat Rev Mol Cell Biol 27, 55–70 (2026).

12. Liebsch, D. & Palatnik, J. F. MicroRNA miR396, GRF transcription factors and GIF co-regulators: a conserved plant growth regulatory module with potential for breeding and biotechnology. Curr. Opin. Plant Biol. 53, 31–42 (2020).

13. Othman, S.M.I.S. et al. Overview of Repressive miRNA Regulation by Short Tandem Target Mimic (STTM): Applications and Impact on Plant Biology. Plants 12, 669 (2023).

14. Park S.J. et al. MicroRNA396 negatively regulates shoot regeneration in tomato. Hortic Res. 11, 291 (2024)

15. Jia T. et al. The miR4407-GmIPT3 Module Orchestrates Shoot Regeneration and Enhances in Planta Transformation in Soybean. Plant Biotechnol. J. 0, 1–3 (2026)

16. Wang, S. et al. Development and application of gene editing in citrus: how and what to do. Hortic. Adv. 2, 31 (2024).

17. Orbovic V. et al. Citrus Transformation Using Mature Tissue Explants. Agrobacterium Protocols, Springer Protocols, 259–274 (2015).

18. Ghosh D. et al. Huanglongbing Pandemic: Current Challenges and Emerging Management Strategies. Plants (Basel). 12(1), 160 (2022).

19. Beltramino, M. et al. ARF2 represses expression of plant GRF transcription factors in a complementary mechanism to microRNA miR396. Plant Physiol. 185, 1798–1813 (2021).

20. Hathwaik, U. et al. An Agrobacterium tumefaciens EHA105-Based GAANTRY Recipient Strain Generates High-Quality Transgenic Arabidopsis and Potato. Microorganisms 14, 421 (2026)

21. Yang CY. et al. MicroRNA396-Targeted SHORT VEGETATIVE PHASE Is Required to Repress Flowering and Is Related to the Development of Abnormal Flower Symptoms by the Phyllody Symptoms1 Effector. Plant Physiol. 168(4), 1702–16 (2015).

22. Li K. et al. Expression of AtLEC2 and AtIPTs promotes embryogenic callus formation and shoot regeneration in tobacco. BMC Plant Biol. 19(1), 314 (2019). doi: 10.1186/s12870-019-1907-7.

23. Hu, W. et al. Kn1 gene overexpression drastically improves genetic transformation efficiencies of citrus cultivars. Plant Cell Tiss Organ Cult 125, 81–91 (2016).

24. Cody, J. P. et al. Direct delivery and fast-treated Agrobacterium co-culture (Fast-TrACC) plant transformation methods for Nicotiana benthamiana. Nat. Protoc. 18, 81–107 (2023)

25. Thilmony R et al. Tissue-specific expression of Ruby in Mexican lime (C. aurantifolia) confers anthocyanin accumulation in fruit. Front. Plant Sci. (2022)

